# FLEXploDIA: Peptidoform Exploration of Spectral Libraries Enables Protein-Focused dia-PASEF Method Design and Validation

**DOI:** 10.64898/2026.12.03.770569

**Authors:** Deeptarup Biswas, Raagasahithi Yarrabadi, Kapish Potula, Liquan Liu, Saicharan Ghantasala, Maaike Beuvink, Oliver Schott, Sinead Greally, Hanno Steen, Judith Steen

**Affiliations:** F.M. Kirby Neurobiology Center, Department of Neurobiology, Boston Children’s Hospital, Harvard Medical School, Boston, MA, 02115, USA; Department of Pathology, Boston Children’s Hospital, Harvard Medical School, Boston, MA, 02115, USA; Tufts University School of Medicine, Boston, MA, 02115, USA

## Abstract

Data-independent acquisition with trapped-ion mobility separation (dia-PASEF) provides peptide-resolved data, including retention time, m/z, and ion-mobility measurements. Current tools select dia-PASEF parameters to maximize proteome coverage from spectral libraries, rather than maximizing coverage of proteoforms, peptides, and peptidoforms (modified peptides) for protein-focused studies. Exploring a spectral library at the level of individual proteoforms and peptidoforms, designing dia-PASEF methods for a chosen protein, and examining acquired and analyzed data are currently labor-intensive processes. Thus, we developed FLEXploDIA, a tool to explore large spectral libraries, curate, extract, and map each peptidoform of a selected protein within the library’s ion cloud (m/z vs. ion mobility). This enables assessment of the protein sequence coverage, modification state, and fragment-ion evidence identified. Several aspects of FLEXploDIA were tested on a library of 260,069 precursors, including in-depth exploration of peptidoforms and their positional isomers, which can be separated by ion mobility and/or retention time or, when co-isolated, distinguished only by site-determining fragment ions. Mapping and exploring these isomers before acquisition guides the design of methods. FLEXploDIA builds user-defined fixed- or variable-width diagonal-PASEF and Slice-PASEF methods that include the precursors of selected proteins, maximize their sequence coverage, and export the method in an instrument-ready format. PASEF Validator compares the acquired data with the library, displaying the peptides and peptidoforms that were identified with the developed dia-PASEF method. FLEXploDIA provides a direct route from peptidoform-level library exploration to protein-focused dia-PASEF acquisition and its validation.

## Introduction

Mass spectrometry (MS) is a quantitative and versatile technology for decoding the proteome, enabling the system-wide mapping of proteins, disease biomarkers, and complex biological states^1,2^. MS-based proteomics has recently undergone a transformative shift from data-dependent acquisition (DDA) to data-independent acquisition (DIA)^3,4^, enabling greater depth of proteome coverage, especially in complex samples. By systematically cycling through broad isolation windows at higher scan speeds than DDA, DIA achieves greater proteome depth and substantially reduces stochastic sampling, thereby increasing the reproducibility of quantitative data. Sensitivity and depth are further improved by trapped-ion mobility spectrometry (TIMS) instruments, which couple chromatographic retention time (RT) and mass-to-charge ratio (*m/z*) with gas-phase ion mobility (IM, 1/K₀) separation^5,6^. This provides a fourth dimension of analytical data that substantially improves the specificity of peptide identification^3,7^. Furthermore, parallel accumulation–serial fragmentation (PASEF) enables a near-100% instrument duty cycle by allowing the mass spectrometer to analyze one ion packet while the TIMS analyzer simultaneously accumulates the next incoming ion package^7^. Ion mobility separation is particularly useful for resolving post-translational modification (PTM) isomerism. For example, a peptide with two potential phosphorylation sites that carries a single phosphate group has the same *m/z* value irrespective of which site is modified (positional isomers); however, positional isomers frequently differ in their collision cross sections (CCS), which can resolve them into distinct coordinates in the ion mobility dimension^8–10^. Although DIA data analysis pipelines can use library-free approaches^11^, experts routinely collect DDA data from a given sample type to build empirical spectral libraries^12^. These libraries are curated reference catalogs of experimentally observed peptide data, including chromatographic retention times, ion mobility measurements, intact peptide *m/z* values and peptide fragment *m/z* values^13,14^. While library-free computational algorithms continue to advance, empirical library-based approaches remain the gold standard for maximizing sensitivity and ensuring robust quantification^15,16^.

Maximizing proteomic depth and capturing elusive targets require a granular examination of the dimensions of the empirical precursor ion cloud^17,18^. Spectronaut and Skyline provide essential frameworks for spectral library generation and for viewing ion clouds in the measured dimensions, and are designed primarily for the analysis of acquired data^19,20^. Standard dia-PASEF methods rely on fixed-geometry isolation windows in the ion mobility and *m/z* dimensions, which often either encompass analytical space devoid of ions or fail to cover high-density ion-cloud regions^21,22^. Consequently, developing sample-specific acquisition methods by first examining the ion cloud is essential for improving proteome and peptidome coverage with quantitative accuracy and sensitivity. Each sample type may require its own isolation geometry that follows the contours of its ion-cloud distribution and density in the *m/z* and IM dimensions^23^. To accommodate these distributions, different dia-PASEF window geometries have been devised. For instance, diagonal-PASEF moves the quadrupole isolation window continuously along the *m/z*–mobility diagonal so that it follows the precursor cloud, synchro-PASEF slices through the precursor cloud with synchronized quadrupole movement, and Slice-PASEF divides the precursor ion space into ion mobility slices that are fragmented in their entirety across frames and subcycles to maximize ion utilization^24,25^. In addition, computational platforms have emerged to analyze empirical peptide library data and to develop acquisition strategies. Notably, the py_diAID package enables automated design of optimal, variable-width dia-PASEF isolation windows by analyzing precursor density in project-specific libraries, thereby achieving near-complete precursor coverage^22^. Collectively, these computational advancements have supported the development of library-specific and sample-aware methods in DIA proteomics^26,27^.

While these computational tools have advanced the field, a gap remains in therapeutic and biomarker discovery and validation studies focused on specific proteins, which require complete coverage of these proteins, their proteoforms, peptides, and peptidoforms with unique PTMs, including cleavage products and chemically modified peptides^28^. For these protein-focused studies, it is critical to verify that an optimized acquisition method captures the specific precursors of interest within the multidimensional space^29^. This verification is especially important for assays such as FLEXIQuant (Full-Length Expressed Stable Isotope-labeled Proteins for Quantification), which uses heavy isotope-labeled full-length standard proteins to quantify target proteoforms and has been extended to tau and to label-free data^30,31^. FLEXIQuant maps modification extent by quantifying all constituent peptides of a protein, which requires harmonized normalized retention times (iRT) for the target protein^32^. This requires an interactive analysis of the spectral library to determine exactly where these specific precursors reside within the IM–*m/z* cloud and to visually verify that the chosen dia-PASEF isolation windows fully encapsulate these ions. Visualization tools for TIMS raw data, such as AlphaTims, and for peptide-level results, such as AlphaMap, facilitate inspection of acquired data and of sequence coverage, and are designed for inspection after acquisition^33,34^. What has been missing is a single environment in which individual proteins or curated target lists can be filtered, visualized, and extracted from large spectral libraries at the peptidoform level, and carried directly into the design of the acquisition method.

To overcome these analytical bottlenecks and bridge the gap between spectral library exploration and precise precursor-level curation, there is a need for an intuitive, integrated pipeline that enables interactive visualization and extraction of peptide-level information for selected proteins from complex spectral libraries. Here, we developed FLEXploDIA, a scalable compendium of applications for exploring, curating, and managing spectral libraries. More importantly, FLEXploDIA extracts the ion clouds of selected proteins, builds protein-focused dia-PASEF methods to maximize the coverage of the target proteins, proteoforms, peptides, and peptidoforms, and compares the library from which a method was designed with the library obtained after acquisition. Each peptide and peptidoform can be examined within the library and the ion cloud to detect even slight changes in retention time, ion mobility, and m/z, thereby resolving positional isomers of PTM-modified peptides when possible. Given that dia-PASEF is inherently data-independent, maximizing the sequence coverage of our selected protein and proteoforms does not necessarily compromise sequencing of the proteome. The precursor coordinates and fragment ions cataloged by FLEXploDIA for each target also provide information to develop targeted methods, e.g., Parallel Reaction Monitoring (PRM). We illustrate the complete workflow, from library exploration and method design to acquisition and validation, with tau (MAPT, 0N4R isoform) as the target protein. A variable-width diagonal-PASEF method, designed in FLEXploDIA, was developed to isolate each precursor identified in the library; it was exported directly to the timsTOF Ultra (Bruker) acquisition software and provided 81% sequence coverage for tau, while identifying about 6,300 proteins per sample using a 40-samples-per-day (SPD) method. FLEXploDIA was also used to design a dia-PASEF method to maximize the global proteome. The method, designed with the same DDA library, was used to acquire data using LCMS methods (40 to 500 SPD), identifying 6,978 to 1,728 proteins, respectively.

## Experimental Procedures

### Cell Culture and Harvesting

HEK293T cells expressing human tau 0N4R (UniProt P10636-6) with a proline-to-serine mutation at position 301 of the 2N4R isoform, P10636-0N4R (P301S), were cultured in Dulbecco’s Modified Eagle Medium (DMEM; Gibco, Thermo Fisher Scientific) supplemented with 10% fetal bovine serum and 1% penicillin-streptomycin (Gibco) at 37 °C in a humidified 5% CO₂ atmosphere. At approximately 80% confluency, cells were detached with 0.25% Trypsin-EDTA (Gibco) for 1 min at 37 °C, neutralized and pelleted at 250 × g for 1 min. The pellet was resuspended in phosphate-buffered saline (PBS, pH 7.4; Gibco) and passed through a 40 µm cell strainer to remove aggregates. Cell concentration and viability were determined by Trypan blue exclusion on a Luna-II Automated Cell Counter (Logos Biosystems), and the suspension was diluted to approximately 2 × 10⁵ cells/mL in PBS, pelleted and stored at −80 °C until lysis.

### Protein Extraction and Digestion

Cell pellets were lysed in 8 M urea and 50 mM ammonium bicarbonate (ABC). Protein concentration was determined by BCA assay, and 50 µg of protein per sample was adjusted to 100 µL with lysis buffer. Cysteines were neither reduced nor alkylated, so cysteine-containing peptides carry free thiols in both the spectral library and the DIA data. Samples were processed with a magnetic bead-based protocol: 20 µL of Sera-Mag SpeedBeads (10 µL each of carboxylate-modified beads, GE Healthcare, Cat. Nos. 45152105050250 and 65152105050250) was added, proteins were bound by adding ethanol to 50% (v/v), and the beads were washed three times with 80% ethanol. Proteins were digested on the beads overnight (18 h) at 37 °C with sequencing-grade modified trypsin (Promega) at 1:25 (w/w) in 50 mM ABC. Peptides were eluted, the beads were rinsed with 50 mM ABC, and the combined supernatants were acidified with formic acid (FA) to 1% (v/v), vacuum-dried and stored at −80 °C until LC-MS analysis.

### Spectral Library Generation

To make the library as deep and as rich in modified peptides as possible, it was built from several DDA-PASEF datasets: fractionated HEK293T digests, which increase the number of identified peptides, and digests of cytokine-treated cells which increase the number of phosphorylated and otherwise modified peptides. The library therefore contains more peptides and modified peptidoforms than a single injection of an unfractionated, untreated digest is expected to yield. Peptides were separated on an Evosep One and analyzed on a timsTOF Ultra mass spectrometer (Bruker Daltonics) in DDA-PASEF mode. Raw files were searched against the human reference proteome (UniProtKB/Swiss-Prot, downloaded September 2025), supplemented with the tau sequence expressed in the cells, with MSFragger in FragPipe (v23.0), using its spectral library-generation workflow with minor changes^14,35^. The library was developed with a broader set of variable modifications; for this study, only phosphorylation (S, T, Y), methionine oxidation and protein N-terminal acetylation were considered, with no fixed cysteine modification. Identifications were filtered at 1% FDR. The library contained 260,069 precursors from 10,329 protein accessions.

### LC-MS Acquisition with FLEXploDIA-Designed dia-PASEF Methods

Vacuum-dried peptides were reconstituted in 0.1% FA, and peptide concentration was determined with the Pierce Quantitative Colorimetric Peptide Assay (Thermo Fisher Scientific). For each injection, 10 ng of HEK293T digest was loaded onto Evotips (Evosep) according to the manufacturer’s instructions and separated on an Evosep One system with the Whisper Zoom methods at 40, 80 and 120 samples per day (SPD) or the Whisper methods at 200, 300 and 500 SPD. The LC system was coupled to a timsTOF Ultra (Bruker Daltonics) through a CaptiveSpray source operated in positive ion mode (capillary voltage, 1,400 V; dry gas, 3.0 L/min at 180 °C). dia-PASEF methods were designed in FLEXploDIA, exported in Bruker format and loaded into timsControl without manual editing; the mobility range of each acquisition was that of its method. Two variable-width diagonal-PASEF methods were acquired. The tau method was designed on the 303 tau precursors of the library (10 windows; 1/K₀ 0.64–1.65; m/z 100–850 at the lower mobility limit, shifted by 1,200 Th across the mobility ramp) and acquired at 40 SPD. The whole-library method was designed on all library precursors (8 windows; 1/K₀ 0.60–1.50; m/z 100–800 at the lower mobility limit, shifted by 990 Th) and acquired at all six throughputs. Each method was acquired in five injections per throughput, and both method files are provided with the data.

### DIA Data Processing

dia-PASEF data were processed with DIA-NN (2.5.1 Academia) using the HEK293T DDA library described above and its TIMS workflow, with identifications filtered at 1% FDR. Proteins and peptides per run were taken from the DIA-NN report^16^. For tau, a precursor was counted as identified in a run when its quantity in that run was greater than zero; peptides were counted as unique stripped sequences, phosphopeptides as unique modified sequences carrying phosphorylation (UniMod:21), phosphosites as unique phosphorylated residues, and summed tau intensity as the sum of the quantities of all tau precursors identified in the run. Peptides were mapped onto the 383-residue tau 0N4R sequence to calculate total, unmodified and phosphopeptide sequence coverage. For residue-level comparisons between throughputs, a peptide was considered detected when it was identified in at least three of the five injections. The empirical library generated by DIA-NN from the five 40 SPD injections with the tau method (report-lib.parquet) was converted with the Library Editor, filtered for tau with the Library Extractor and used as the acquired library in the PASEF Validator (Fig. 5B).

### FLEXploDIA Software Framework

FLEXploDIA is a desktop application written in Python that runs locally and presents its interface in a web browser through the Gradio framework. Its five modules share a common data model (Fig. 1): the Library Explorer; the Library Editor, comprising the Library Optimizer, Library Extractor and Library Merger; the Prot./Pep. Cloud Viz.; the Method Developer; and the PASEF Validator. The modules read tabular spectral libraries (TSV, CSV or TXT) from DIA-NN, FragPipe or Bruker ProteoScape, and DIA-NN .parquet libraries after conversion in the Library Editor, optionally with a FASTA file and existing PASEF method files. Every intermediate product (a harmonized library, a sub-library, a method or a comparison table) can be exported and reloaded in another module or used in external software. Libraries are read in chunks with pandas, so that libraries of several gigabytes can be summarized on a standard desktop computer, and counts, distributions and correlations are computed on every precursor, defined by its modified sequence, charge and precursor m/z. A tool-wide filter can exclude selected precursor charge states (for example, +1) from every module. Scatter plots display up to 50,000 randomly selected precursors (10,000 in the three-dimensional view), colored by the density of the complete set, and fragment-level views use a random sample of whole precursors with all of their library fragments. Plots are rendered with Plotly (WebGL). FLEXploDIA is available as a standalone 64-bit Windows executable built with PyInstaller that needs no Python installation, and as an online version on Hugging Face Spaces for libraries up to about 50 MB.

**Figure 1.**
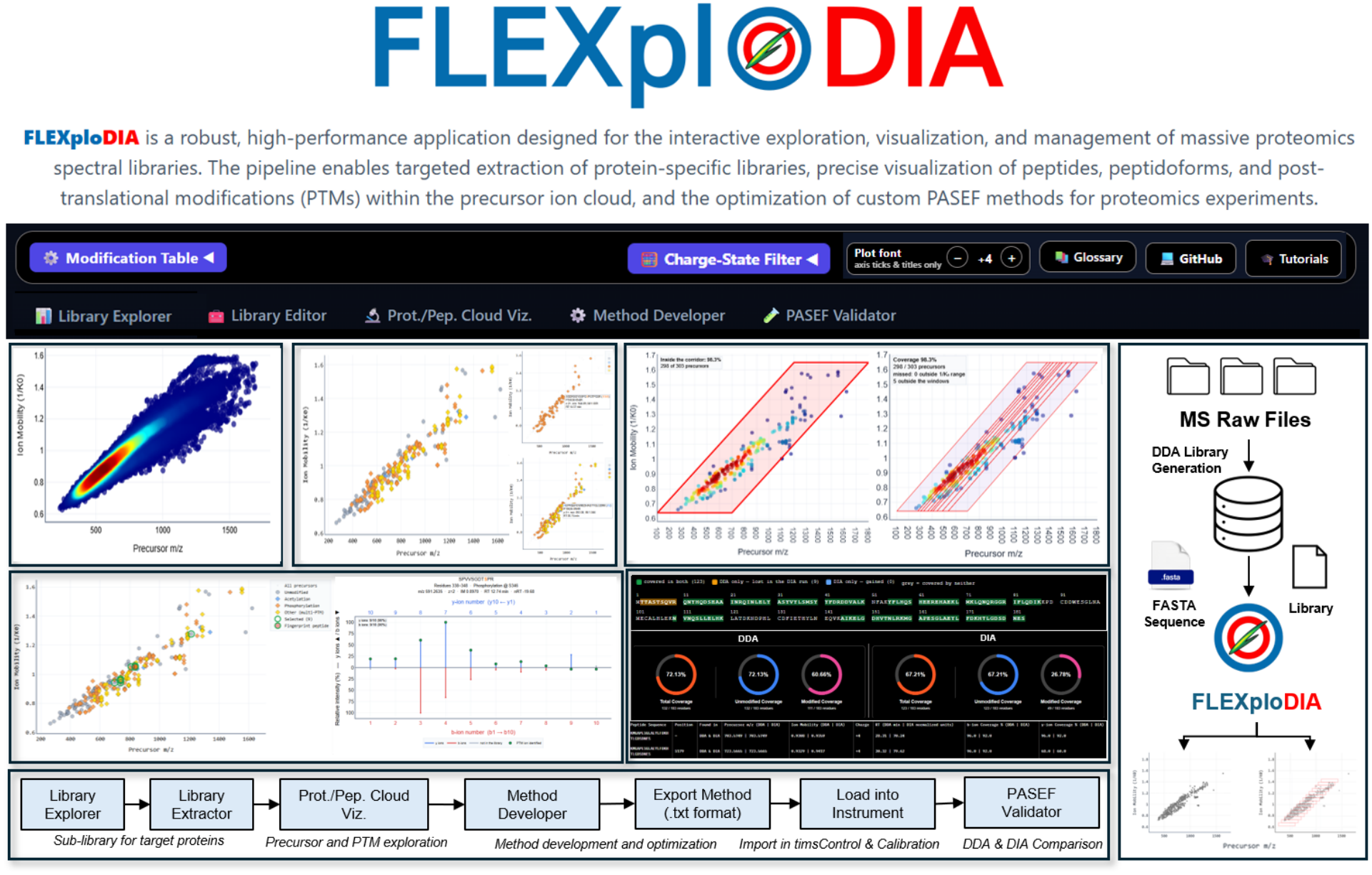
Overview of FLEXploDIA. The interface **(top)** organizes the application into five modules: Library Explorer, Library Editor (which includes the Library Extractor), Prot./Pep. Cloud Viz., Method Developer and PASEF Validator, with tool-wide settings for modification names and colors, precursor charge-state filtering and plot fonts. The figure shows representative views from different proteins and libraries. **Top row, left to right:** the precursor ion cloud of a complete spectral library in the m/z–1/K₀ plane; the precursors of a protein colored by modification type, with hover inspection of individual precursors; and a diagonal corridor and the diagonal-PASEF windows derived from it, overlaid on the precursor cloud. **Middle row:** a peptidoform cloud with selected peptidoforms and the fragment-ion fingerprint of one of them (phosphorylated), and the PASEF Validator comparison of a representative protein in the DDA library used for method design and in the DIA library obtained after acquisition. **Right:** a spectral library generated from DDA raw files is loaded together with the protein FASTA sequence, and FLEXploDIA returns visualizations of the precursor cloud and acquisition methods. **Bottom:** the workflow, from library exploration and extraction of a target sub-library, through precursor and PTM exploration and method development, to export of the method as a text file, import into timsControl with quadrupole calibration, and comparison of the DDA and DIA libraries after acquisition.

**Figure 2.**
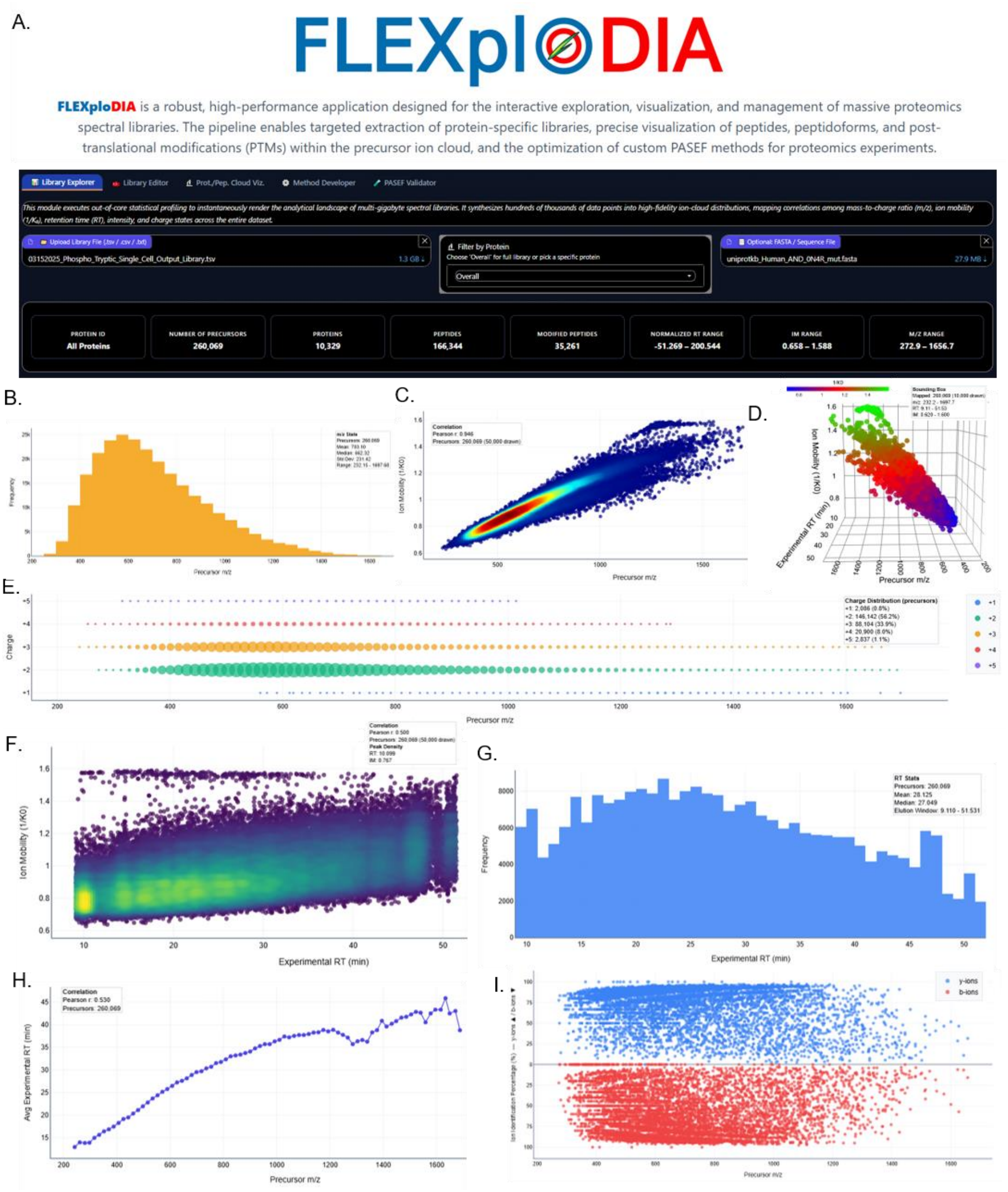
Global profiling of a deep spectral library in the Library Explorer. (A) Library Explorer after loading the HEK293T DDA-PASEF library and the optional FASTA file. Without filtering, the module reports 260,069 precursors, 10,329 protein accessions, 166,344 peptides and 35,261 modified peptides. (B) Distribution of precursor m/z. (C) Ion cloud (precursor m/z versus 1/K₀) colored by precursor density (Pearson r = 0.946). (D) Three-dimensional view of precursor m/z, 1/K₀ and experimental RT, colored by 1/K₀. (E) Precursor charge versus precursor m/z, with marker size reflecting the number of precursors; the inset gives the charge distribution. (F) Ion mobility versus experimental RT, colored by precursor density (Pearson r = 0.500). (G) Distribution of experimental RT (elution window 9.1–51.5 min; median 27.0 min). (H) Average experimental RT versus precursor m/z. (I) Percentage of library y-ions (upward) and b-ions (downward) for each precursor versus precursor m/z.

Sequence coverage is calculated against the supplied FASTA entry, or against the UniProt sequence when no FASTA file is given, as the fraction of residues covered by at least one library peptide (total coverage), at least one unmodified peptide (unmodified coverage) or at least one modified peptidoform (modified coverage); for tau, the sequence expressed in the cells was supplied. Modifications are parsed from UniMod-annotated sequences, translated into names (for example, UniMod:21, phosphorylation; UniMod:35, oxidation) and reported in protein coordinates, and missed cleavages are counted according to tryptic cleavage rules. For each selected peptidoform, a fragment-ion fingerprint shows which b- and y-ions are present in the library, their relative intensities, and whether fragments containing the modified residue were identified. In the Method Developer, a diagonal-PASEF method is defined by a corridor (its m/z edges at the lower mobility limit and the m/z shift across the mobility ramp) divided into windows of fixed or variable width. A series of related methods is generated by shifting all boundaries stepwise by a fraction of the precursor share per window. A Slice-PASEF method is defined by its mobility range and step per window, its isolation m/z start and end, the m/z offset per mobility step, the isolation window width and the number of frame repeats. Every candidate method is scored by the number and percentage of library precursors inside its windows, overall and per window, and by the precursors outside the mobility range or between windows, and is exported in Bruker format together with an interactive plot. The PASEF Validator matches the peptidoforms of one protein between a design (DDA) library and an acquired (DIA-NN) library, classifies them as found in both, only in the DDA library or only in the DIA data, and maps the result onto the protein sequence.

### Experimental Design and Statistical Rationale

This study describes a software tool, and the experiments were designed to demonstrate each module rather than to test biological hypotheses. One DDA-PASEF spectral library from HEK293T cells (260,069 precursors) served as the reference library for all demonstrations. Tau (MAPT; 0N4R isoform), a disease-relevant protein whose isoform- and modification-specific coverage motivates targeted acquisition and which is expressed in the cells used here, was the target protein throughout (Figs. 3–5)^36,37^. To show that methods exported from FLEXploDIA run on the instrument, a single HEK293T digest (10 ng per injection) was acquired with the tau method at 40 SPD and with the whole-library method at 40, 80, 120, 200, 300 and 500 SPD, in five injections each (35 runs in total). Because these acquisitions were not intended to compare acquisition schemes, no statistical hypothesis testing was performed; bar charts report the mean ± SD of the five injections, and residue-level coverage is based on peptides identified in at least three of them.

**Figure 3.**
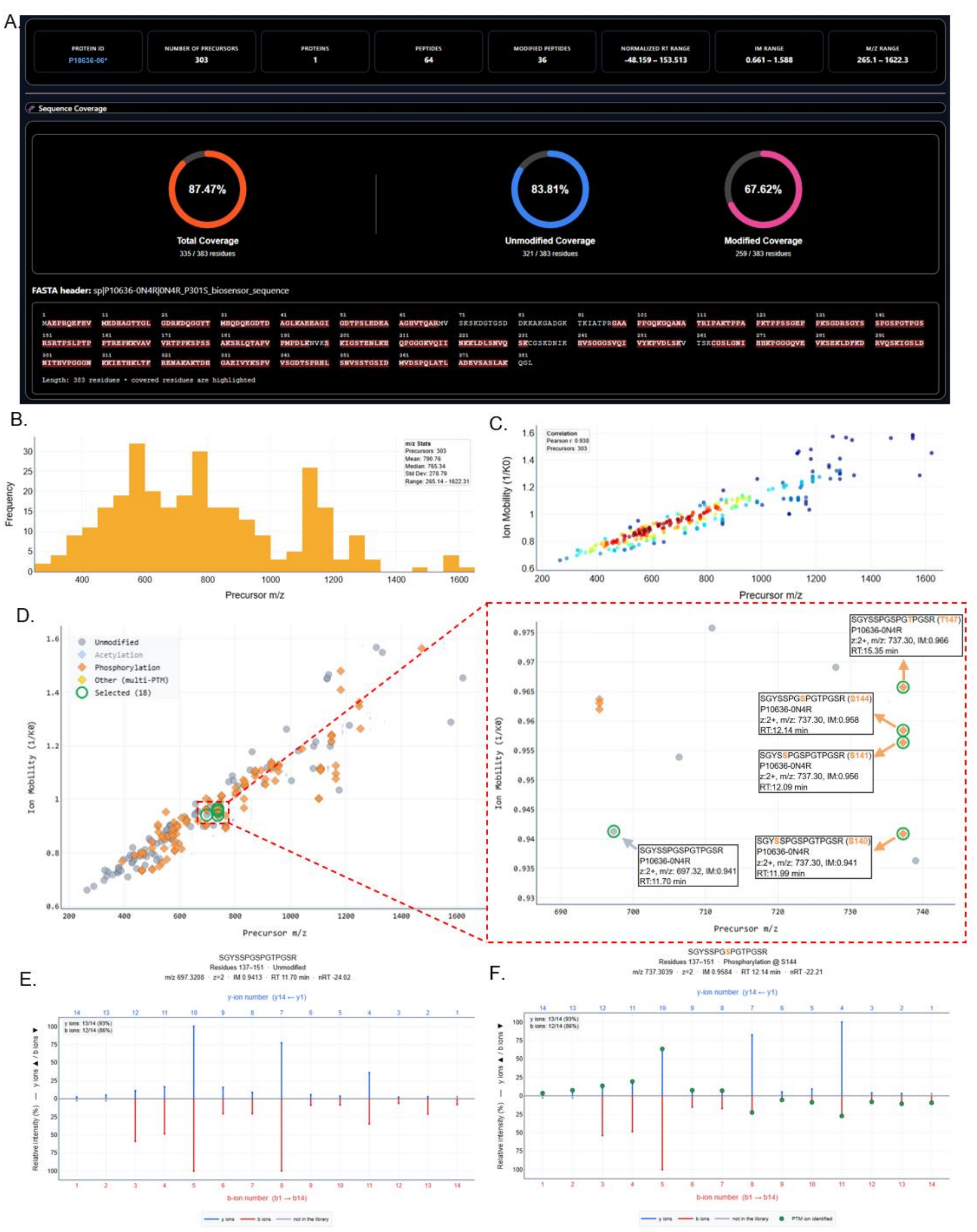
Peptidoform-level exploration of tau in the Library Explorer and Prot./Pep. Cloud Viz. (A) Summary of the tau 0N4R (UniProt P10636-6) precursors extracted from the HEK293T library (303 precursors, 64 peptides, 36 modified peptides) and sequence coverage: total 87.47% (335/383 aa residues), shown above the FASTA sequence with covered residues highlighted. The asterisk after the protein identifier denotes the P301S mutant sequence (B) Distribution of precursor m/z. (C) Ion mobility versus precursor m/z, colored by density (Pearson r = 0.93). (D) Tau peptidoforms in m/z and 1/K₀, colored by modification class; green circles mark the 18 selected peptidoforms of SGYSSPGSPGTPGSR (residues 137–151). The enlarged region (right) shows the unmodified peptide (m/z 697.32; 1/K₀ 0.941; RT 11.70 min) and its isomers phosphorylated at S140 (1/K₀ 0.941), S141 (0.956; 12.09 min), S144 (0.958; 12.14 min) and T147 (0.966; 15.35 min), all at m/z 737.30. (E, F) Fragment-ion fingerprints of unmodified SGYSSPGSPGTPGSR (E) and of the isomer phosphorylated at S144 (F); y-Ions are plotted upward and b-ions downward by relative intensity; gray marks fragments not in the library, and green markers indicate identified fragments that contain the phosphorylated residue.

**Figure 4.**
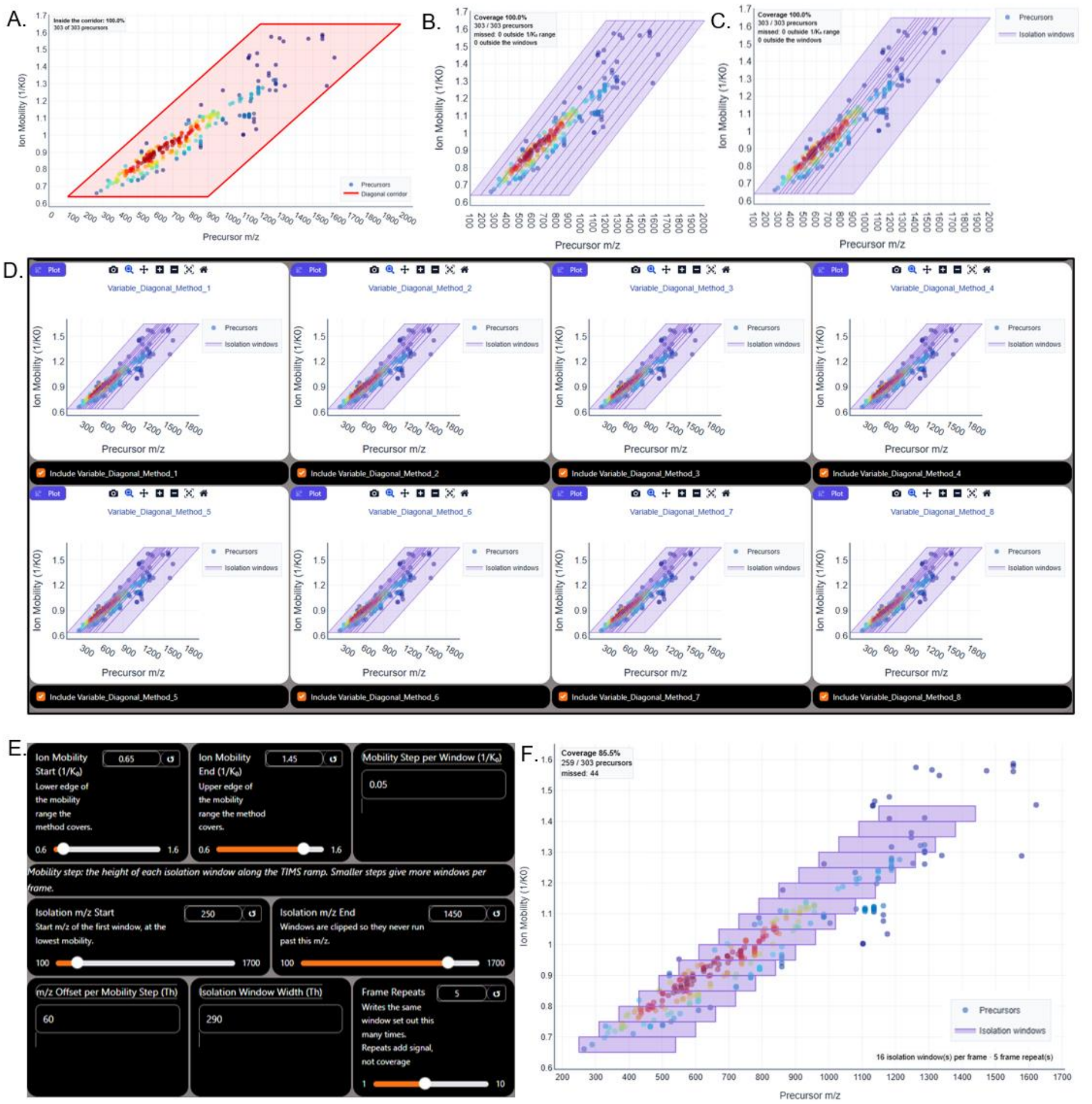
Design of protein-specific diagonal-PASEF and Slice-PASEF methods in the Method Developer. (A) Diagonal corridor (red) defined over the 303 tau precursors (B) Fixed-width diagonal-PASEF method with 10 equally wide windows derived from the corridor. (C) Variable-width method with 10 windows from the same corridor; window widths range from 21.6 to 299.0 Th (21.6–37.2 Th in the densest region of the precursor cloud). Both methods isolate all 303 precursors, with none outside the mobility range or between windows. (D) Eight variable-width diagonal-PASEF methods generated in one step, each overlaid on the tau precursors and selectable for export. (E) Parameter panel for Slice-PASEF design: 1/K₀ range and mobility step per window, isolation m/z start and end, m/z offset per mobility step, isolation window width and frame repeats. (F) Resulting Slice-PASEF scheme over the tau precursors (1/K₀ 0.65–1.45 in steps of 0.05; 290 Th windows starting at m/z 250, shifted by 60 Th per mobility step and clipped at m/z 1,450; 16 windows per frame, five frame repeats), isolating 259 of the 303 precursors (85.5%).

**Figure 5.**
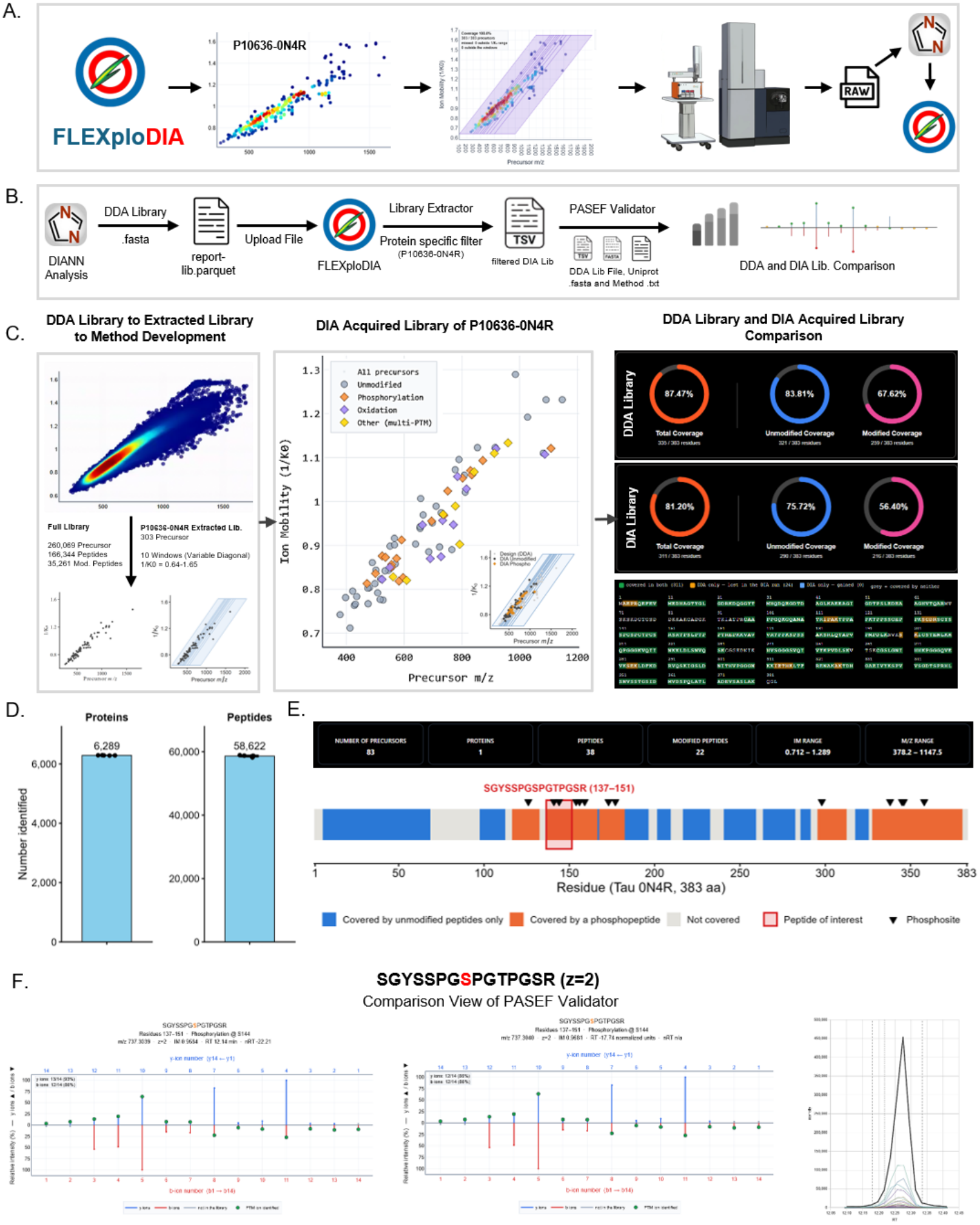
End-to-end application of FLEXploDIA to tau, from method design to acquisition and validation. (A) Workflow. The tau precursors extracted from the HEK293T DDA library are used in FLEXploDIA to design a variable-width diagonal-PASEF method, which is acquired on an Evosep One coupled to a timsTOF Ultra; the raw files are searched with DIA-NN, and the resulting library is uploaded to FLEXploDIA. (B) Validation path. DIA-NN analysis with the DDA library and FASTA file produces a spectral library (report-lib.parquet), which is uploaded to FLEXploDIA, filtered for tau in the Library Extractor and compared with the DDA library in the PASEF Validator, together with the UniProt FASTA file and the method file. (C) Left: from the full HEK293T library (Fig. 2) to the extracted tau library (303 precursors) and the acquired method (10 variable-width windows, 1/K₀ 0.64–1.65). Middle: tau peptidoforms in the DIA library, colored by modification class; the inset overlays the design (DDA) precursors and the unmodified and phosphorylated DIA precursors on the method windows. Right: sequence coverage in the DDA library (87.47%) and in the DIA library (81.20%), and the residue map showing residues covered in both libraries (green, 311), only in the DDA library (orange, 24) or only in the DIA library (blue, 0). (D) Proteins and peptides identified per injection with the tau method at 40 samples per day (SPD); bars show the mean ± SD of five injections and dots individual injections. (E) Summary of the tau DIA library and its coverage of the tau 0N4R sequence (311 of 383 aa residues): blue, covered by unmodified peptides only; orange, covered by a phosphopeptide; gray, not covered. Triangles mark phosphosites, and the red box marks SGYSSPGSPGTPGSR (residues 137–151). (F) PASEF Validator comparison view of SGYSSPGSPGTPGSR phosphorylated at S144 (z = 2): fragment-ion fingerprints in the DDA library (left; 13 of 14 y-ions and 12 of 14 b-ions) and in the DIA library (middle; 12 of 14 y-ions and b-ions), and the extracted-ion chromatograms of the precursor in DIA-NN Viewer (right).

## Results

### FLEXploDIA Integrates Library Exploration, Curation, Method Design and Validation

FLEXploDIA is an end-to-end pipeline that starts from a spectral library and ends with an instrument-ready acquisition method and its post-acquisition evaluation (Fig. 1). Its interface brings together five modules, arranged in the order in which they are typically used, and tool-wide settings that apply to all of them: a Modification Table that names and colors modifications, and a charge-state filter that removes selected precursor charge states, such as +1, from every analysis.

#### Library Explorer

This module profiles an entire spectral library, or one protein selected from it. It reports the numbers of proteins, peptides, precursors and modified peptides with their m/z, 1/K₀ and RT ranges, and draws eleven plots relating m/z, 1/K₀, RT, intensity and charge state, including the ion cloud colored by precursor density and a three-dimensional m/z × 1/K₀ × RT view. With a FASTA file, it also maps the sequence coverage of the selected protein. Libraries are read in chunks, so multi-gigabyte libraries can be profiled on a standard computer (desktop version).

#### Library Editor

This module prepares libraries with three tools. The “Library Optimizer” converts DIA-NN (TSV or .parquet), FragPipe and Bruker ProteoScape libraries to a common layout, splits protein groups so that each row carries one UniProt accession and one gene, checks entries against the FASTA used for the search and records the outcome for every row. The “Library Extractor” removes selected modifications and keeps or removes proteins, chosen individually or as a list and optionally with all their isoforms, to produce a focused sub-library. The “Library Merger” combines two libraries, optionally removing rows of the first that also occur in the second.

#### Prot./Pep. Cloud Viz

This module maps the peptides and peptidoforms of a selected protein in the ion cloud (1/K₀ vs. m/z), against the rest of the library in gray, with marker shape and color distinguishing unmodified, singly modified and multiply modified forms. A status log summarizes the protein’s precursors by modification, charge state and missed cleavages, and sequence coverage is reported against the FASTA file or the UniProt sequence. Users can filter peptidoforms by modification and select individual forms or all forms of one sequence, including positional isomers; each selected form is listed with its charge, m/z, 1/K₀ and RT and shown as a fragment-ion fingerprint of the b- and y-ions present in the library. dia-PASEF, diagonal-PASEF and Slice-PASEF windows can be overlaid to check which target precursors they isolate.

#### Method Developer

This module designs PASEF acquisition methods from the precursors of a library or an extracted sub-library. For diagonal-PASEF, users position a corridor over the precursor band and divide it into windows of fixed or variable width, the latter placed according to precursor density, as a single method or a series of related methods. For Slice-PASEF, users set the mobility range and step, the window width and the m/z offset per step. Every method is scored by the precursors it isolates, per window and overall, and exported in Bruker format with an interactive plot.

#### PASEF Validator

This module closes the loop between method design and acquisition. For each protein, it compares the DDA library from which a method was designed with the DIA-NN library obtained after acquisition, classifies peptidoforms as found in both, only in the DDA library or only in the DIA data, maps residue-level sequence coverage for both, and shows both sets side by side in the ion cloud, with the method windows overlaid, fragment-ion fingerprints and a merged peptidoform table.

### Global Profiling of a Deep Spectral Library

We first loaded the HEK293T DDA-PASEF library (a 1.3 GB TSV file) into the Library Explorer together with the FASTA file. Without filtering, the module reported 260,069 precursors, 10,329 protein accessions, 166,344 peptides and 35,261 modified peptides (Fig. 2A), spanning m/z 232–1,698 (Fig. 2B) and 1/K₀ 0.62–1.60 (Fig. 2D). The m/z distribution shows at a glance where the precursors of the library lie and therefore which m/z range an acquisition method must cover. In the ion cloud (precursor m/z vs. 1/K₀; Fig. 2C), colored by local precursor density, most tryptic precursors fall in a narrow diagonal band (Pearson r = 0.946), the region that diagonal-PASEF windows are designed to follow, and the three-dimensional view adds experimental RT (Fig. 2D).

The charge-resolved view (Fig. 2E) separates precursors by charge state. Doubly and triply charged precursors made up 90% of the library, whereas singly charged precursors were rare (0.8%). Because each charge state occupies its own m/z range and mobility trend, this view shows where isolation windows should be placed and which regions, such as that of singly charged ions, can be excluded from the design, either by window placement or with the charge-state filter. The Library Explorer also relates precursor coordinates to chromatography and to fragment evidence. Ion mobility increased moderately with experimental RT (Fig. 2F), precursors eluted between 9.1 and 51.5 min (Fig. 2G), and average RT increased with precursor m/z (Fig. 2H). Finally, the percentage of library y- and b-ions per precursor (Fig. 2I) shows how completely the fragmentation of each precursor is represented, the evidence on which the fragment-ion fingerprints of individual peptidoforms are later built.

### Sequence Coverage and Peptidoform Profiling of a Target Protein

Protein-focused studies require an in-depth, granular exploration of the precursors and peptidoforms of the target protein in the library. Any protein of interest can be selected in the Library Explorer, or extracted with the Library Extractor, to obtain its peptide-resolved profile. For tau 0N4R, the extracted sub-library contained 303 precursors from 64 peptides, 36 of them modified (Fig. 3A). With the FASTA sequence of the isoform expressed in the cells, the module mapped coverage at the residue level: 87.47%, 83.81% and 67.62% of the 383 residues were covered by all, unmodified and modified peptides, respectively, with covered residues highlighted on the sequence (Fig. 3A). The tau precursor m/z distribution (Fig. 3B) and ion cloud (Fig. 3C) show where the target peptides lie in the m/z and ion mobility dimensions; this precursor space, rather than that of the whole library, defines the protein-focused method designed below. The views available for the whole library are also available for the protein (Supplemental Fig. S1A–F), and the percentage of library b- and y-ions per precursor (Supplemental Fig. S1G) flags precursors with sparse fragment evidence before they are prioritized for targeting; the doubly phosphorylated SGYSSPGSPGTPGSR, for example, has 86% of its y-ions but only 64% of its b-ions in the library.

### Ion Mobility, Retention Time and Fragment Ions Resolve Positional Isomers

Sequence coverage shows which residues are represented in the library, but not whether peptides modified at different sites can be distinguished; we therefore next examined the tau peptidoforms and their positional isomers. In the Prot./Pep. Cloud Viz., tau peptidoforms are shown within the ion cloud; unmodified vs modified peptides are distinguished by marker shape (circles vs rhombus), while colors show modification class (Fig. 3D). The status log summarizes the protein at the peptidoform level: Of the 303 tau precursors, 31% were unmodified, and 69% displayed one or more PTMs - the majority identified were phosphorylations (Supplemental Fig. S2A). For the peptide with the sequence SGYSSPGSPGTPGSR (residues 137–151 of the 0N4R isoform), the library contained 18 peptidoforms, including the unmodified peptide (m/z 697.32, 2+) and four singly phosphorylated isomers at S140, S141, S144 and T147 (*m/z* 737.30, 2+) (Supplementary Table 1). When the singly phosphorylated precursor at m/z 737.30 (2+) was selected, the ion cloud positions of this ion, as displayed by FLEXploDIA, reveal positional isomers (Supplemental Fig. S2B, C). These positional isomers exhibit slight differences in retention times and ion mobility, suggesting that the gas-phase structures differ. Notably, this peptide spans S144 and T147 of the 0N4R isoform (S202 and T205 in 2N4R numbering), whose double phosphorylation forms the epitope of the phospho-tau antibody AT8^38^. This antibody is used widely by pathologists for postmortem diagnosis and by the Alzheimer’s research community.

The isomers occupied distinct coordinates (Fig. 3D), but not all were separable by ion mobility or retention time. The pT147 form had the highest 1/K₀ and eluted more than 3 min after the others, whereas the pS141 and pS144 forms differed by only 0.002 in 1/K₀ and 0.05 min in RT and therefore fall in the same isolation window. For such isomers, the fragment-ion fingerprint provides the key positional PTM evidence (Fig. 3E, F). The fingerprints of the unmodified peptide and of the pS144 isomer each contained 13 of 14 y-ions and 12 of 14 b-ions, and the peptide fragmentation fingerprint marks the identified fragments that carry the phosphorylated residue; ions b5–b7 and y8–y10, which contain S141 or S144 but not both, are the ones that distinguish the two co-mobile peptide positional isomers. Knowing these coordinates and the fragment evidence before acquisition identifies the isomers that co-isolate in the ion mobility dimension and can therefore be distinguished by retention time and/or site-determining fragment ions in the MS2 data.

### Design of Protein-Focused Diagonal-PASEF and Slice-PASEF Methods

The tau precursors and peptidoforms mapped in the ion cloud were next used to design acquisition methods in the Method Developer, which translates the precursor coordinates of a library or sub-library into instrument-ready isolation windows. For tau, a diagonal corridor spanning 1/K₀ 0.64–1.65, with m/z edges of 100 and 850 at the lower mobility limit and an m/z shift of 1,200 Th across the mobility ramp, enclosed all 303 extracted precursors (Fig. 4A). Dividing this corridor into 10 equally wide windows ignores where the tau precursors are concentrated (Fig. 4B). A variable-width method with the same number of windows instead places the boundaries at equal shares of the precursor distribution, so that each window isolates a similar number of precursors: the windows narrowed to 22–37 Th in the densest part of the cloud and widened at its sparse edges (Fig. 4C, Supplementary Table 2). Both methods isolated all 303 precursors, with none outside the mobility range or between windows. The construction of the variable-width windows, their overlay on the tau peptidoforms, and the import and quadrupole calibration of the exported file in timsControl are shown in Supplemental Fig. S3. The module can also generate a series of related variable-width methods in one step, each overlaid on the target precursors, scored and selectable for export (Fig. 4D). The variable-width method of Fig. 4C was exported in Bruker format and acquired without modification, as described below.

For Slice-PASEF, the configuration panel sets the mobility range and step, the m/z start and end, the m/z offset per mobility step, the window width and the number of frame repeats (Fig. 4E). With 1/K₀ 0.65–1.45 in steps of 0.05 and 290 Th windows starting at m/z 250, shifted by 60 Th per step and clipped at m/z 1,450, the module produced a staircase of 16 windows per frame, within the 300 Th quadrupole isolation limit, that followed the tau precursor band and isolated 259 of the 303 precursors (85.5%; Fig. 4F).

### End-to-End Application: From Library to Acquisition

The tau-focused methods, designed in silico to include all target precursors, were followed through a seamless pipeline from the library to the instrument and back to validation (Fig. 5A, B). The variable-width diagonal-PASEF method designed on the 303 tau precursors (10 windows; Fig. 4C) was loaded directly into the timsTOF Ultra acquisition software without modification and acquired at 40 SPD in five injections of HEK293T digest (Fig. 5C, left). Although the method was built around a single protein, it remains a DIA method that fragments every precursor within its windows, and each injection identified on average 6,289 proteins and 58,622 peptides (Fig. 5D). For reference, a method designed in the same way on the whole library identified about 7,000 proteins at the same throughput (Supplemental Fig. S5A).

To show that FLEXploDIA methods also run across throughputs, the whole-library method (8 windows) was acquired at 40, 80 and 120 SPD with Whisper Zoom gradients and at 200, 300 and 500 SPD with Whisper gradients (Supplemental Fig. S5). Proteome depth decreased with throughput, from about 7,000 to 1,700 proteins per injection, whereas tau was identified at every throughput, with residue-level sequence coverage of 63–77% and phosphopeptides lost first as the gradients shortened (Supplemental Fig. S5C–F).

### Closing the Loop: Comparing Design and Acquired Libraries

The DIA-NN library from the five tau-method injections was loaded into FLEXploDIA, filtered for tau with the Library Extractor and compared with the design library in the PASEF Validator (Fig. 5B). It contained 83 tau precursors from 38 peptides, 22 of them modified, and its peptidoforms, unmodified and phosphorylated, fell within the windows designed from the library (Fig. 5C, middle; Fig. 5E). The acquired library covered 81.20% of the tau sequence, compared with 87.47% for the design library: 311 residues were covered in both, 24 only in the design library and none only in the acquired data, as expected for a library-based search (Fig. 5C, right). Modified coverage fell more than total coverage, from 67.62% to 56.40%. This difference is consistent with the composition of the design library: the library was assembled from fractionated digests and cytokine-treated cells to be as deep and as rich in modified peptides as possible (303 tau precursors), whereas the acquired library comes from single injections of an untreated digest. The Validator shows, residue by residue and peptidoform by peptidoform, which parts of the target were recovered, and which were not, so that each can be traced back to the library and to the method windows.

At the peptidoform level, the Validator places the fragment-ion fingerprints of a precursor in the two libraries side by side. For SGYSSPGSPGTPGSR phosphorylated at S144, the AT8-site isomer examined above, the acquired library reproduced the precursor m/z and, within 0.01, the 1/K₀ of the design library, and it contained 12 of 14 y-ions and 12 of 14 b-ions, compared with 13 and 12 in the design library, with a matching fragment pattern and a single, well-defined elution peak in DIA-NN Viewer (Fig. 5F, Supplementary Table 3). Five further tau precursors, unmodified and phosphorylated and spread across the sequence, showed the same agreement (Supplemental Fig. S4), including the doubly phosphorylated SGYSSPGSPGTPGSR and VAVVRTPPKSPSSAK. This residue- and peptidoform-level comparison tells the user which targets a method captured and which require a revised method or additional acquisitions.

## Discussion

dia-PASEF adds trapped ion mobility to retention time and m/z information, increasing precursor selectivity and sensitivity^39^. Using these dimensions to study and target a specific protein, rather than for the proteome, requires information including: 1) Knowledge of the positions of peptides and peptidoforms in the ion cloud, 2) Development of a novel dia-PASEF method defining isolation windows that encompass the protein-specific ions, and 3) Validation of the novel dia-PASEF acquisition method ensuring that the targeted protein-specific ions are sequenced. FLEXploDIA addresses these three steps in a single application. It enables exploration of an existing spectral library, identifies peptides and peptidoforms of a chosen protein within the dimensions of the ion cloud (retention time, ion mobility, MS1 and MS2), converts those coordinates into instrument-ready diagonal-PASEF and Slice-PASEF methods, and compares the newly acquired spectral library obtained with the FLEXploDIA dia-PASEF method with the original library. Using the deeply characterized tau protein as the target^30,36,40^, we completed the entire workflow from library to dia-PASEF method development, method export directly to the mass spectrometer, data acquisition and analyses, followed by validation using FLEXploDIA.

Several established tools address parts of this workflow, each for its own purpose. Skyline and Spectronaut provide comprehensive library, chromatogram, and quantitative views for data analysis; AlphaTims and AlphaViz give fast access to raw timsTOF data and to the evidence behind identifications; and AlphaMap maps peptides and PTMs onto protein sequences^19,33,34,41,42^. These tools are designed to work either after acquisition or at the protein sequence level. py_diAID and other data driven strategies have made density-guided window design routine for maximizing coverage of the whole precursor population. FLEXploDIA addresses a different question, taking a peptide-centric approach that maximizes the exploration of a selected protein’s peptides and peptidoforms, in addition to the whole precursor population. Its unit of interest is the individual gene target: every precursor of the library, every peptidoform of a selected protein, and every acquisition dia-PASEF window of a candidate method are shown in the same coordinate system, so that the consequence of a design choice for a given target is visible before any experiment on the instrument is performed. Once the ideal in silico dia-PASEF method is designed and deployed on the mass spectrometer, the resulting data can be explored, examined, and validated within the FLEXploDIA platform. Because it reads and writes standard library and method formats, its sub-libraries and methods can be exported to the other available tools previously mentioned. FLEXploDIA is versatile and can handle the size of current spectral libraries, which contain up to millions of precursor spectra from deep, multi-fraction datasets. These libraries are read in chunks, identifying the chunk containing the spectral species of interest and the distribution of all precursors across the chunks. Thus, the 1.3 GB library used here could be explored on a standard desktop computer, providing spectral library-wide summaries down to the level of a single protein.

Exploring individual targets matters most for modified proteoforms. Targeted assays and the measurement of stoichiometry using methods such as FLEXIQuant rely on capturing all constituent unmodified peptides of a protein and their PTMs^30,31^. Methods optimized for the bulk of tryptic precursors favor the dense, mostly unmodified center of the ion cloud, whereas phosphorylation and other modifications shift precursors in mass and can change their collisional cross sections, moving them away from that center. Showing the peptidoforms of a protein against the whole library, along with their sequence coverage and modification states, makes these forms visible before a dia-PASEF method is built to include and sequence these forms. The tau example also illustrates why a single separation dimension is insufficient. The four singly phosphorylated isomers of SGYSSPGSPGTPGSR share their m/z; pS140 and pT147 were set apart by ion mobility, and pT147 also by retention time, consistent with reports that many positional isomers differ in CCS and can be resolved by TIMS, whereas pS141 and pS144 were nearly co-mobile and co-eluting, so that only site-determining fragment ions distinguish them. Because the AT8 sites S202 and T205 lie next to S198 and S199, this distinction determines whether site-specific phosphorylation of tau can be quantified, and FLEXploDIA shows, isomer by isomer, which mobility, chromatography, or fragment ions will carry it.

Diagonal-PASEF and Slice-PASEF use the m/z and ion mobility measurements to improve precursor sampling but parameters selected have defined geometries provided by custom scripts or chosen from standard vendor methods^24,25^. The FLEXploDIA Method Developer provides a visual read of the parameters, enabling various parametric combinations: fixed- and variable-width windows and Slice-PASEF windows, which can be visualized and placed to encompass the target precursors identified in the ion cloud. The selected method parameters can be tested in silico and scored before exporting the dia-PASEF method to the mass spectrometer. For tau, a variable-width diagonal method that isolated all 303 tau precursors in the library was exported to a mass spectrometer and used to acquire data from HEK293T cells expressing tau without manual editing. At 40 SPD (LC gradient – 32.5 minutes), the method achieved 81% tau-sequence coverage while identifying approximately 6,300 proteins per sample in parallel. Thus, while this method targets all peptides derived from one protein - tau, it also delivers proteome-scale data from the analysis. The PASEF Validator compares the spectral library from the new dia-PASEF method to the spectra in the DDA library used by FLEXploDIA. The fragment-ion fingerprints of recovered precursors, including the AT8-site isomer, were consistent with those of the library. A method designed in the same way for the whole library also ran at 40 to 500 SPD; tau was identified in every analysis, irrespective of the length of the LC gradient. We observed that phospho-peptides were the first peptides not identified in the DIA data. A possible reason is that shorter gradients produce narrower peaks; hence, more ions are included within each dia-PASEF window. Phospho-peptides are less basic and hence cannot compete for proton charge in a crowd of more basic ions, thereby reducing flyability and detection. These data show that FLEXploDIA output is executable and verifiable on the instrument, and that protein-focused methods can also collect respectable global proteome data in the dia-PASEF mode. Establishing systematic comparisons across targets, sample types, and instruments will be enabled by FLEXploDia.

FLEXploDIA works from a spectral library, but the library need not be empirical: predicted libraries generated elsewhere can be uploaded in the same format and used in the same way. Coverage scores currently report whether a precursor falls inside an isolation window; adding the expected abundance and co-isolation load of each window will bring these scores closer to the likelihood of detection, which the PASEF Validator now confirms after acquisition. Recalibration of library mobility and retention time to the acquisition conditions will keep the designed windows matched to the precursors when calibration or chromatography changes. The acquisition of Slice-PASEF schemes and methods built for protein panels is supported at the design stage but is not currently included. By connecting library exploration, target extraction, method design and post-acquisition validation in one application, FLEXploDIA turns the spectral library a laboratory already has into acquisition methods built around the proteins and peptidoforms that matter for a study, and shows afterward which of them were captured. This target-centered loop applies wherever specific proteoforms, rather than the whole proteome, are the object of measurement, from site-specific PTM analysis to biomarker verification and stoichiometric assays such as FLEXIQuant.

## Data Availability

The mass spectrometry proteomics data, including the raw files, have been deposited to the ProteomeXchange Consortium via the jPOST partner repository (dataset identifiers PXD088254 and JPST005125), and the FLEXploDIA code has been archived at Zenodo; both will be made publicly available upon publication. The online version of FLEXploDIA, along with demo files, tutorials, associated information and Windows executable files, is available at https://github.com/DeepHMS/FLEXploDIA.

## Supplemental Data

This article contains supplemental data.

## Author Contributions

D.B., H.S. and J.S. conceptualized the tool; D.B. designed the backend, logic of the tool and the tool’s architecture; D.B., R.Y. and K.P. developed the user interface. D.B. and L.L. designed and performed method-testing experiments. D.B. and S.Gh. experimentally tested the methods on the instrument. D.B. performed the data analysis. D.B., R.Y., S.Gh., M.B., S.Gr. and O.S. tested the tool and contributed to its evaluation through reviews, suggestions and feedback. D.B. and J.S. wrote the manuscript. J.S. and H.S. supervised the project, acquired funding and provided feedback on the manuscript. All authors read and approved the final manuscript.

## Conflicts of Interest

All authors declare no competing interests.

## Acknowledgments

We thank Boston Children’s Hospital for institutional support and access to its research facilities and the members of the Steen laboratories for testing FLEXploDIA and for their feedback on its interface and documentation. We are grateful to the developers of DIA-NN and FragPipe, and to Hugging Face for hosting the online version of FLEXploDIA. Elements of figures were created in BioRender: Created in BioRender. https://BioRender.com/. We thank the jPOST team for hosting the mass spectrometry data in jPOSTrepo^43^, and the ProteomeXchange^44^ Consortium for dataset dissemination.

## Funding and Additional Information

This work was partially supported by a Cell Discovery Network (CDN) Grant (2025) awarded to D.B. We are grateful to the TC and Rainwater Charitable Foundation and The Michael J. Fox Foundation.

## Notes

### Competing Interest Statement

The authors have declared no competing interest.

