## Supplemental Data for "FLEXploDIA: Peptidoform Exploration of Spectral Libraries Enables Protein-Focused dia-PASEF Method Design and Validation"

*Corresponding author: Judith.Steen@childrens.harvard.edu

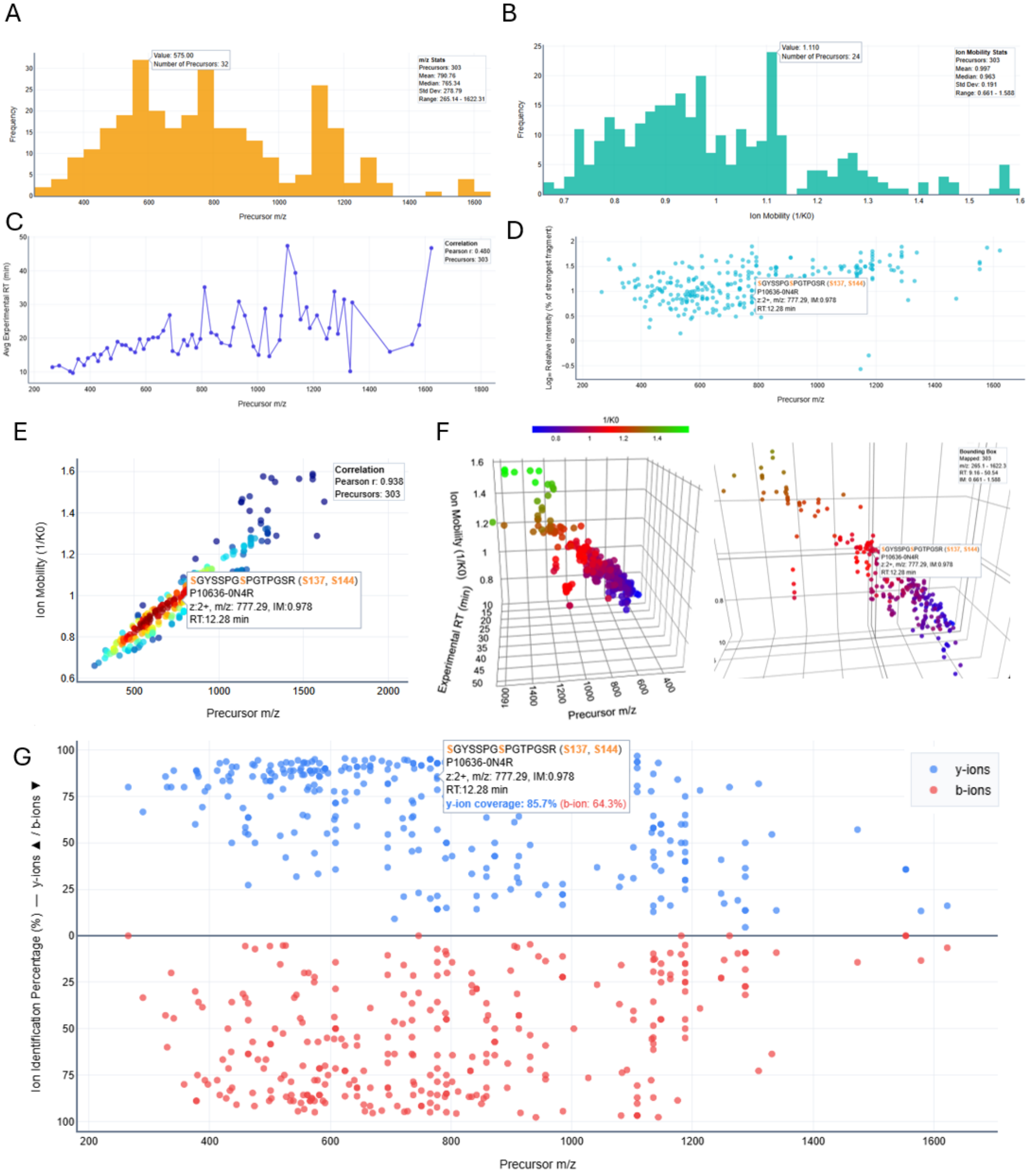


**Supplemental Figure S1. Library Explorer views of the extracted tau library**

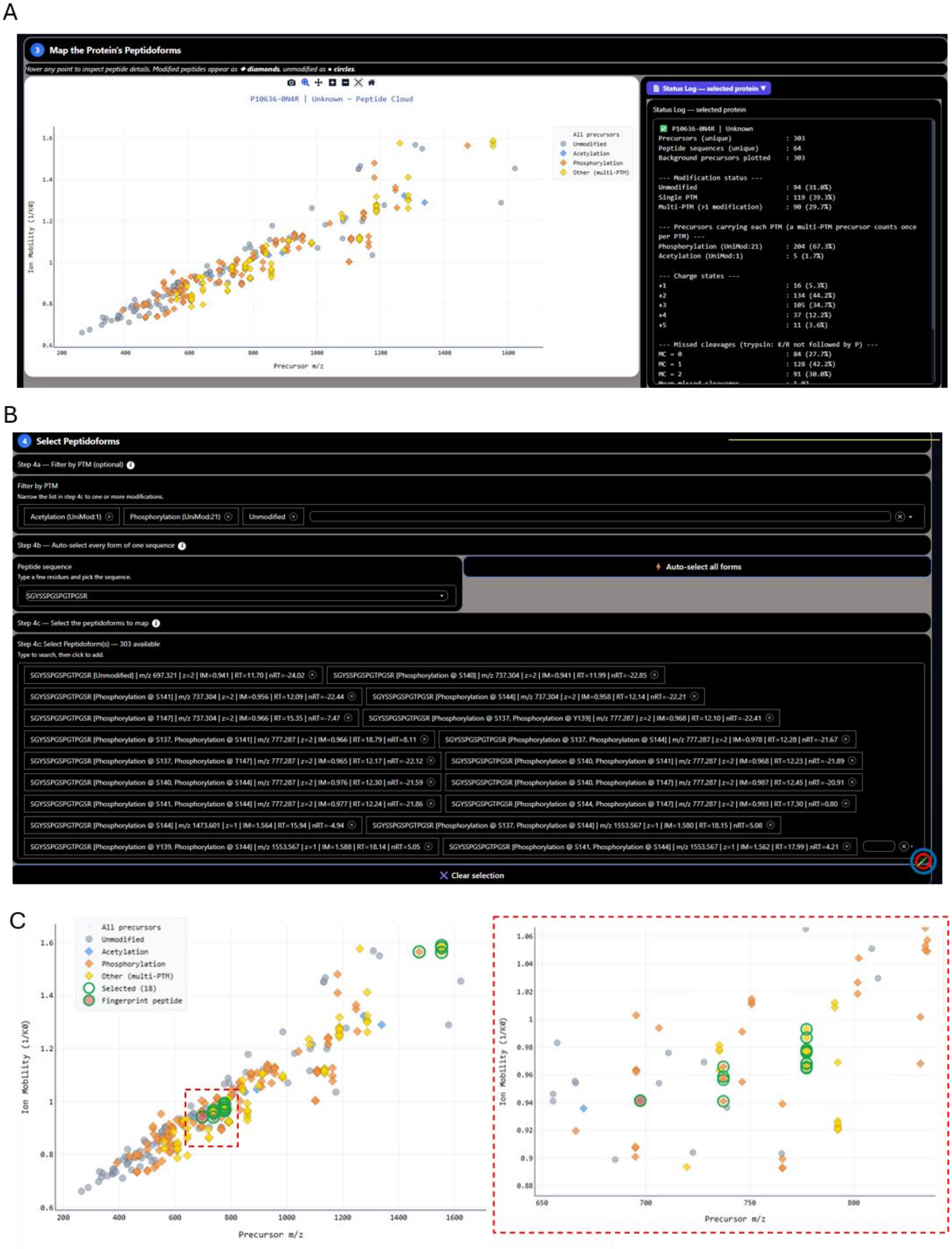


**Supplemental Figure S2. Peptidoform selection for tau in Prot./Pep. Cloud Viz.**

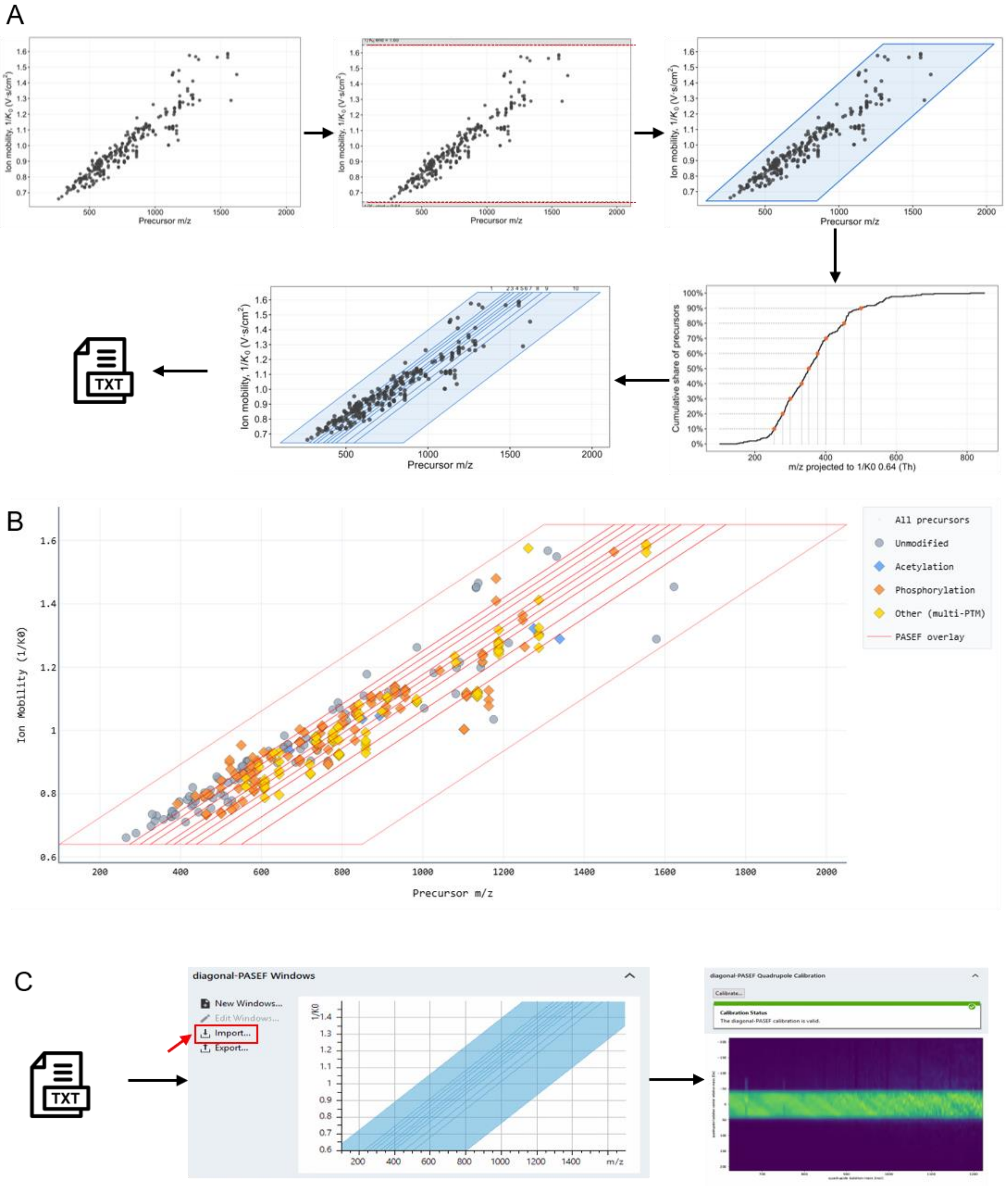


**Supplemental Figure S3. Construction and instrument implementation of a variable-width diagonal-PASEF method.**

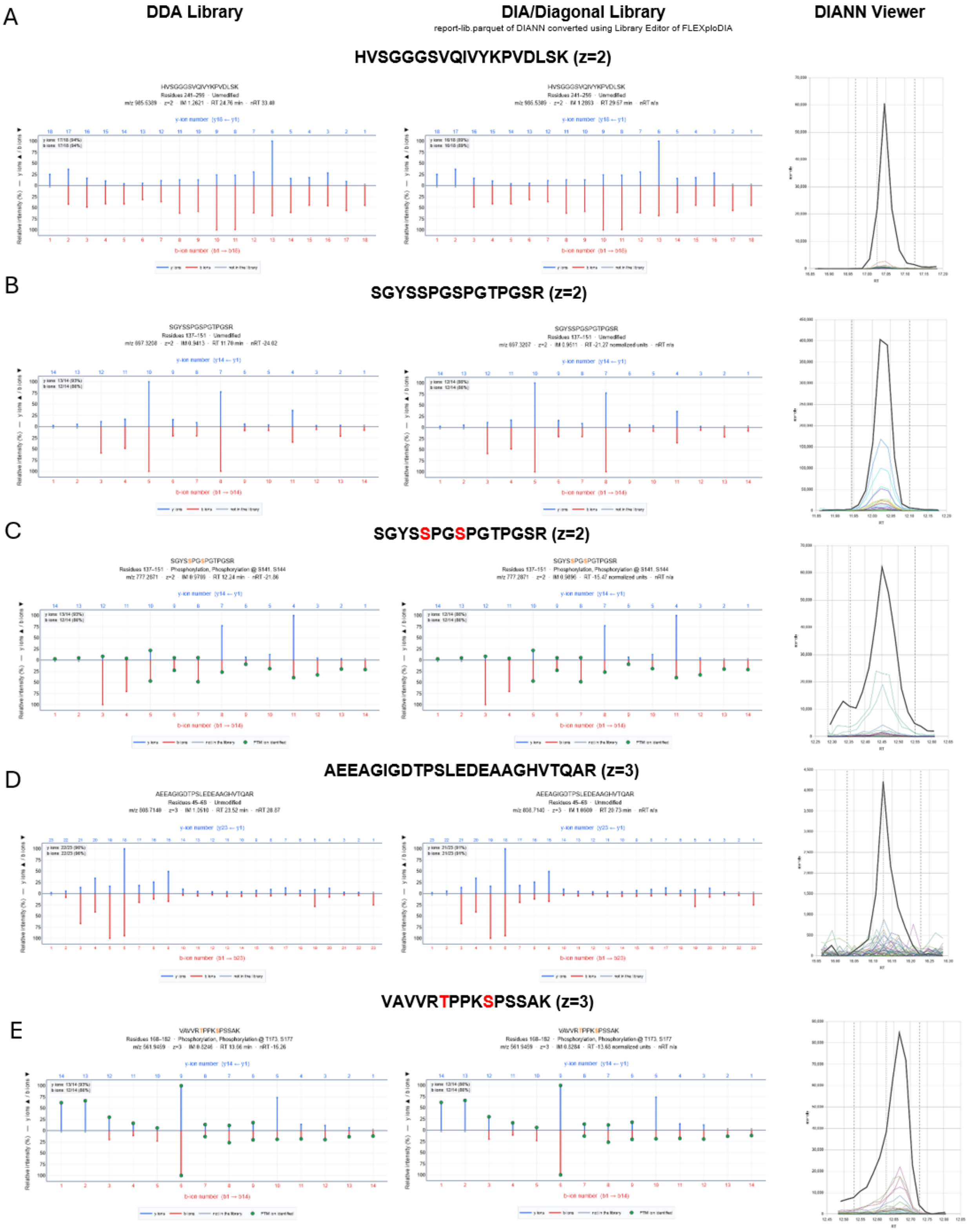


**Supplemental Figure S4. Fragment-ion evidence for tau precursors in the design and acquired libraries.**

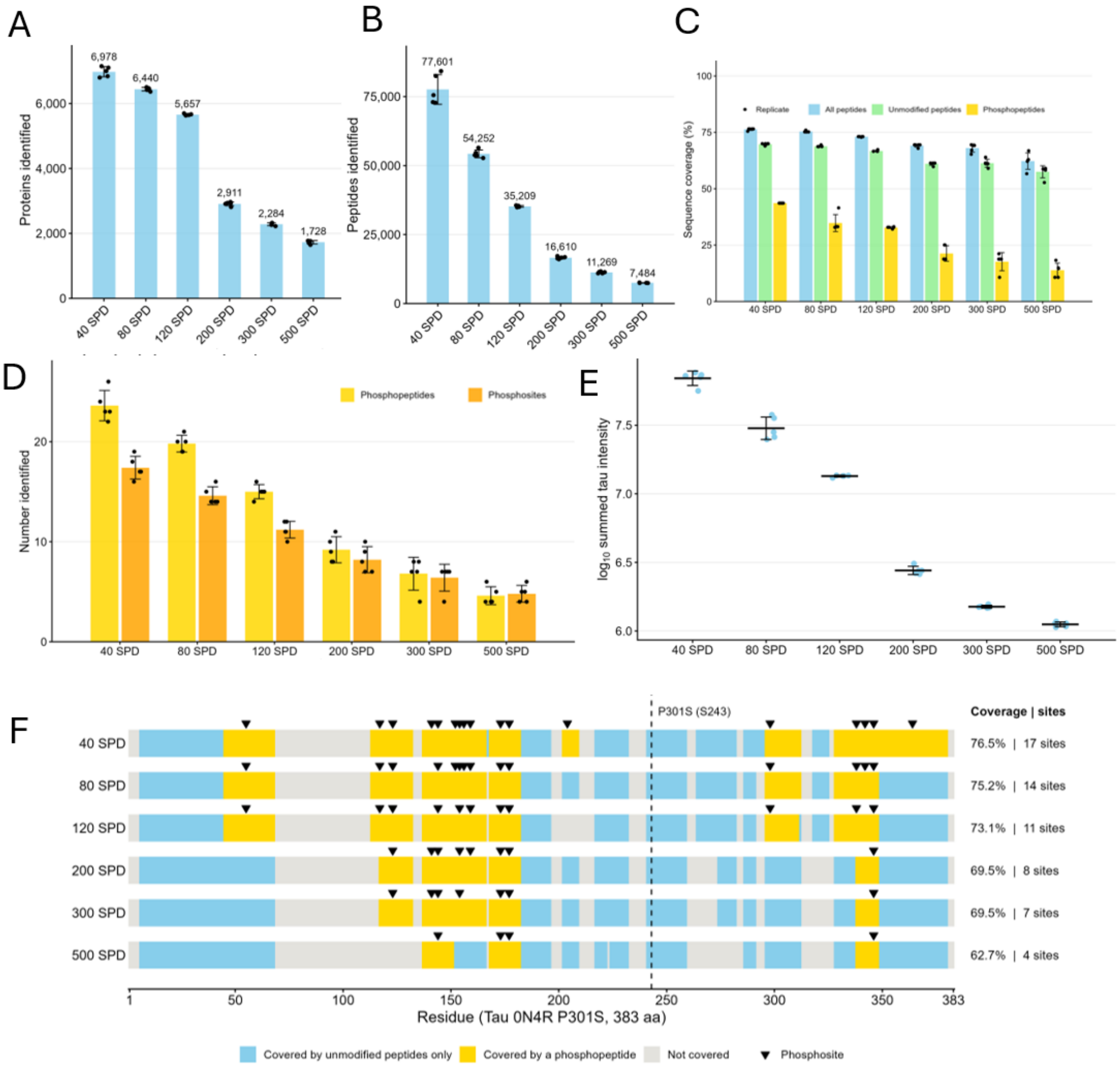


**Supplemental Figure S5. A FLEXploDIA diagonal-PASEF method acquired across Evosep throughputs.**

### Supplemental Figure Legends

**Supplemental Figure S1. Library Explorer views of the extracted tau library.** All panels show the 303 tau precursors. (A) Distribution of precursor m/z. (B) Distribution of $1/K_0$. (C) Average experimental RT versus precursor m/z. (D) $Log_{10}$ relative intensity versus precursor m/z. (E) Ion mobility versus precursor m/z, colored by density (Pearson $r = 0.938$), with hover information for SGYSSPGSPGTPGSR phosphorylated at S137 and S144 ($z = 2$, m/z 777.29, $1/K_0$ 0.978, RT 12.28 min). (F) Three-dimensional view of precursor m/z, experimental RT and $1/K_0$, colored by $1/K_0$, with an enlarged view around the same precursor (right). (G) Percentage of library y-ions (upward) and b-ions (downward) for each precursor versus precursor m/z; the highlighted precursor has 85.7% of its y-ions and 64.3% of its b-ions in the library.

**Supplemental Figure S2. Peptidoform selection for tau in Prot./Pep. Cloud Viz.** (A) Tau peptide cloud colored by modification class, with the status log for the selected protein: 303 precursors from 64 peptide sequences, of which 31.0% are unmodified, 39.3% carry one PTM and 29.7% more than one, together with the charge-state and missed-cleavage distributions. (B) Peptidoform selection. The list can be narrowed by PTM, and every form of one sequence can be selected at once; here, the 18 peptidoforms of SGYSSPGSPGTPGSR, each listed with its m/z, charge, $1/K_0$, RT and normalized RT. (C) The selected peptidoforms (green circles) in the peptide cloud, with the surrounding region enlarged (right).

**Supplemental Figure S3. Construction and instrument implementation of a variable-width diagonal-PASEF method.** (A) Step-by-step construction from the tau precursors. Precursors are plotted in the m/z–$1/K_0$ plane (top left). The ion mobility range of the TIMS ramp is set (dashed lines, top middle). A diagonal corridor is then defined by its m/z start and end at the lower mobility limit and by the m/z shift across the ramp, so that it follows the slope of the precursor cloud (top right). Precursors inside the corridor are projected along the corridor direction to the lower mobility limit, and their cumulative distribution is used to place window boundaries at equal precursor shares (orange points, bottom right). Window widths are kept within the 300 Th quadrupole isolation limit, giving narrow windows where precursors are dense and wide windows at the sparse edges. The resulting 10 windows are shown over the precursor cloud (bottom middle; window numbers at top), and the method is exported as a timsControl-compatible text file (bottom left). (B) The final windows (red lines; corridor outline in light red) overlaid on the tau precursors colored by modification state, so that coverage of modified peptidoforms can be checked before acquisition. (C) The exported file is imported into timsControl (diagonal-PASEF Windows, Import; red box), where the window layout is displayed across the acquisition $1/K_0$ and m/z range (middle), and the diagonal-PASEF quadrupole calibration is confirmed as valid before acquisition (right).

**Supplemental Figure S4. Fragment-ion evidence for tau precursors in the design and acquired libraries.** For five tau precursors: PASEF Validator fragment-ion fingerprints in the DDA library used for method design (left) and in the DIA library obtained after acquisition (middle; DIA-NN report-lib.parquet converted with the Library Editor), and the extracted-ion chromatograms in DIA-NN Viewer (right). (A) HVSGGGSVQIVYKPVDLSK (z = 2; residues 241–259). (B) SGYSSPGSPGTPGSR (z = 2; residues 137–151). (C) SGYSSPGSPGTPGSR phosphorylated at S141 and S144 (z = 2). (D) AEEAGIGDTPSLEDEAAGHVTQAR (z = 3; residues 45–68). (E) VAVVRTPPKSPSSAK phosphorylated at T173 and S177 (z = 3; residues 168–182). y-Ions are plotted upward and b-ions downward by relative intensity; green markers indicate identified fragments that contain the phosphorylated residue.

**Supplemental Figure S5. A FLEXploDIA diagonal-PASEF method acquired across Evosep throughputs.** HEK293T digest was acquired with the variable-width diagonal-PASEF method designed on the whole HEK293T library (8 windows; $1/K_0$ 0.60–1.50) at 40, 80 and 120 samples per day (SPD; Whisper Zoom method) and at 200, 300 and 500 SPD (Whisper method), with five injections per throughput. (A) Proteins and (B) peptides identified per injection. (C) Tau sequence coverage per injection by all peptides, unmodified peptides and phosphopeptides. (D) Tau phosphopeptides (unique phosphopeptidoforms) and phosphosites (unique residues) per injection. (E) $Log_{10}$ summed tau intensity per injection. (F) Residue-level tau coverage at each throughput, counting peptides detected in at least three of the five injections: blue, covered by unmodified peptides only; yellow, covered by a phosphopeptide; gray, not covered. Triangles mark phosphosites, and coverage and the number of phosphosites are given at right. Bars and horizontal lines show the mean, error bars the SD and dots individual injections.

**Supplementary Table S1.** Peptidoforms of SGYSSPGSPGTPGSR in the tau design library, with precursor m/z, charge, $1/K_0$, retention time and fragment-ion coverage.

**Supplementary Table S2**. Window table of the tau-focused variable-width diagonal-PASEF method, as exported for timsControl.

**Supplementary Table S3.** Comparison of selected tau precursors in the design (DDA) and acquired (DIA) libraries.

FLEXploDIA: Analysis Code & Supplementary Data (Version 1.4) [Computer software]. Zenodo. https://doi.org/10.5281/zenodo.24716673
